# FIRST REPORT OF *PARAHENIPAVIRUS* IN THE UNITED KINGDOM IDENTIFIES A PREVIOUSLY OVERLOOKED OPEN READING FRAME AND REVEALS STEPWISE DIVERSIFICATION OF GENE CONTENT

**DOI:** 10.64898/2026.12.16.774493

**Authors:** Dan Maskell, Tiernan Briggs, Joan Amaya-Cuesta, Audra-Lynne Schlachter, David Jorge, Matthieu Bernard, Dan Henderson, Courtney Graham, Graham Smith, Yogesh K Gupta, Lorraine M McElhinney, Mirjam Schilling

## Abstract

Members of the genus *Parahenipavirus* (*PhV*) are *Henipavirus*-like rodent- and shrew-associated paramyxoviruses. Despite a growing number of available genomes and the reported zoonotic potential of two members, *PhV* remains poorly characterised, particularly with limited understanding of the unique accessory proteins that define the genus. Here, we used comparative metagenomic surveillance of native *Sorex minutus*, *Sorex araneus*, and *Neomys fodiens* and invasive *Crocidura russula,* across three regions of England. PhV was detected in *S. araneus* and *C. russula*, representing the first report of the genus in the United Kingdom.

Although *PhV* was only detected in three out of eleven *S. araneus* specimens, frequent co-infection enabled the recovery of eight near-complete genomes representing at least seven novel lineages. Additionally, the previously described Denwin virus was identified in eleven out of thirty-two *C. russula* specimens. Phylogeny and comparative genomic analysis revealed three distinct genomic architectures within *PhV* and identified a previously overlooked open reading frame (ORF) encoding a putative accessory protein we term “XA” (X-associated) that is present in all available *PhV* genomes. In conjunction with the previously described X and X1 hypothetical proteins, XA forms a repertoire of hypothetical accessory proteins, unique to *PhV,* that we propose to term the “accessory X locus”. Structural predictions, multimer modelling, and sequence analysis further revealed lineage-specific motifs within this “accessory X locus”, providing a framework for future experimental investigation of these uncharacterised accessory proteins.

## Introduction

Henipaviruses (genus *Henipavirus*) are enveloped, negative-sense, linear single-stranded RNA viruses belonging to the family *Paramyxoviridae* (subfamily *Orthoparamyxovirinae*). Since the emergence of Hendra virus (*Henipavirus hendraense*) in Australia in the 1990s and the subsequent identification of Nipah virus (*Henipavirus nipahense*) in Southeast Asia, henipaviruses have been recognised as important zoonotic pathogens capable of causing severe disease in humans and livestock (Eaton et al., 2006). Fruit bats/flying foxes (family *Pteropodidae*) serve as their principal natural reservoirs and henipaviruses generally remain asymptomatic in those species.

Expanding surveillance of wildlife has revealed that the diversity of Henipa-like viruses extends well beyond bats (Caruso & Edwards, 2023). Among these, the recently established genus *Parahenipavirus* (*PhV*) comprises a diverse group of predominantly shrew-associated (with infrequent detections in rodents) viruses that form the sister lineage to *Henipavirus* (ICTV, 2023). Since the initial identification of Mojiang virus in rats (Wu et al., 2014), numerous additional PhVs have been described throughout Europe, Asia, and most recently North America, substantially expanding the known diversity and geographic distribution of the genus (Caruso & Edwards, 2023; Chen et al., 2023; Gong et al., 2024; Haring et al., 2024; Horemans et al., 2023; Lee et al., 2021; Parry et al., 2025; Vanmechelen et al., 2022; Wu et al., 2014; Zhang et al., 2022). Although Langya virus has demonstrated zoonotic potential (Zhang et al., 2022) and Mojiang virus has been implicated in fatal human pneumonia (Wu et al., 2014), comparatively little is known regarding the biology, evolution, or host interactions of PhVs.

While sharing the canonical paramyxovirus genome organisation, PhVs are distinguished from classical henipaviruses by a small accessory open reading frame (ORF), X, associated with the fusion (F) gene (ICTV, 2023). The hypothetical X protein is conserved throughout the genus but has no recognised homologues or experimentally determined function. More recently, a second hypothetical protein with independent transcription, X1, was described in Ninorex virus (Horemans et al., 2023) and has subsequently been recognised in a small number of *Sorex*-associated viruses. Despite their potential significance, neither X nor X1 has been extensively investigated, and their expression and biological function during infection has yet to be experimentally confirmed. Consequently, the diversity, evolutionary history and potential roles of these accessory proteins remain largely unexplored.

Although an increasing number of *PhV* genomes are now available, genomic sampling is heavily biased towards viruses recovered from white-toothed shrews (*Crocidurinae* spp.), whereas comparatively few genomes have been characterised from red-toothed shrews (subfamily *Soricinae*) (Caruso & Edwards, 2023; Navaratnarajah & Cattaneo, 2025). Previous studies have suggested that *Sorex*-associated viruses (namely Ninorex virus) may represent a distinct evolutionary lineage (Horemans et al., 2023), but limited genomic representation has hindered comparative analyses of accessory genome evolution. Expanding sampling of this underrepresented lineage therefore provides an opportunity to investigate how accessory elements and conserved sequence features have diversified throughout the evolution of the genus.

Shrews are increasingly recognised as important reservoirs of mammalian viruses, harbouring diverse members of the *Paramyxoviridae*, *Hantaviridae, Arenaviridae, Bornaviridae*, and numerous other viral families (Gong et al., 2024). The United Kingdom supports three native shrew species – the common shrew (*Sorex araneus*), the Eurasian pygmy shrew (*S. minutus*), and the Eurasian water shrew (*Neomys fodiens*) – in addition to established populations of the invasive greater white-toothed shrew (*Crocidura russula*) (Smith et al., 2025). The latter has previously been shown to harbour Denwin *PhV* in continental Europe (Vanmechelen et al., 2022) and has attracted considerable ecological concern following its initial introduction into Ireland, where it has been associated with declines in native shrew populations (McDevitt et al., 2014; Nally et al., 2016). Comparative surveillance of native and invasive shrews therefore provides an opportunity to investigate both the distribution and evolutionary diversity of PhVs within the United Kingdom.

Here, we report the first detection of *PhV* in the United Kingdom through metagenomic surveillance of native and invasive shrews, recovering eight near-complete consensus genomes representing at least seven previously undescribed viruses from *Sorex araneus*, in addition to the introduction of Denwin virus to the UK via invasive *C. russula*. These genomes substantially expand representation of the *Soricinae*-associated *PhV* lineage. Comparative genomic and phylogenetic analyses identify a previously overlooked overlapping ORF and reveal three discrete accessory genome architectures. Using structural prediction, sequence conservation, and AlphaFold3-multimer modelling, we further characterise the hypothetical accessory proteins encoded at the proposed “accessory X locus” and suggest experimentally tractable hypotheses for future investigation regarding their potential roles in viral biology and host interactions.

## Results

### Recovery of eight *Parahenipavirus* genomes identifies a previously overlooked overlapping ORF and three genomic architectures

Shrews were sampled under Natural England licence or collected *post mortem* in three geographically distinct regions in England between 2023 and 2025. In Nottingham, 10 and 12 *C. russula* specimens were collected in 2023 and 2024 respectively. Sampling in Durham in 2023 and 2024 resulted in the collection of 6 *C. russula*, *3 S. araneus*, 1 *S. minutus*, and 4 *C. russula,* 6 *S. araneus*, and *1 N. fodiens* specimens respectively.

Sampling throughout 2025 in Surrey resulted in the collection of 2 *S. araneus* and 2 *S. minutus* specimens. In total, 32 *C. russula,* 11 *S. araneus*, 3 *S. minutus*, and 1 *N. fodiens* specimens were collected throughout the study (**Figure 1A**).

**Figure 1:**
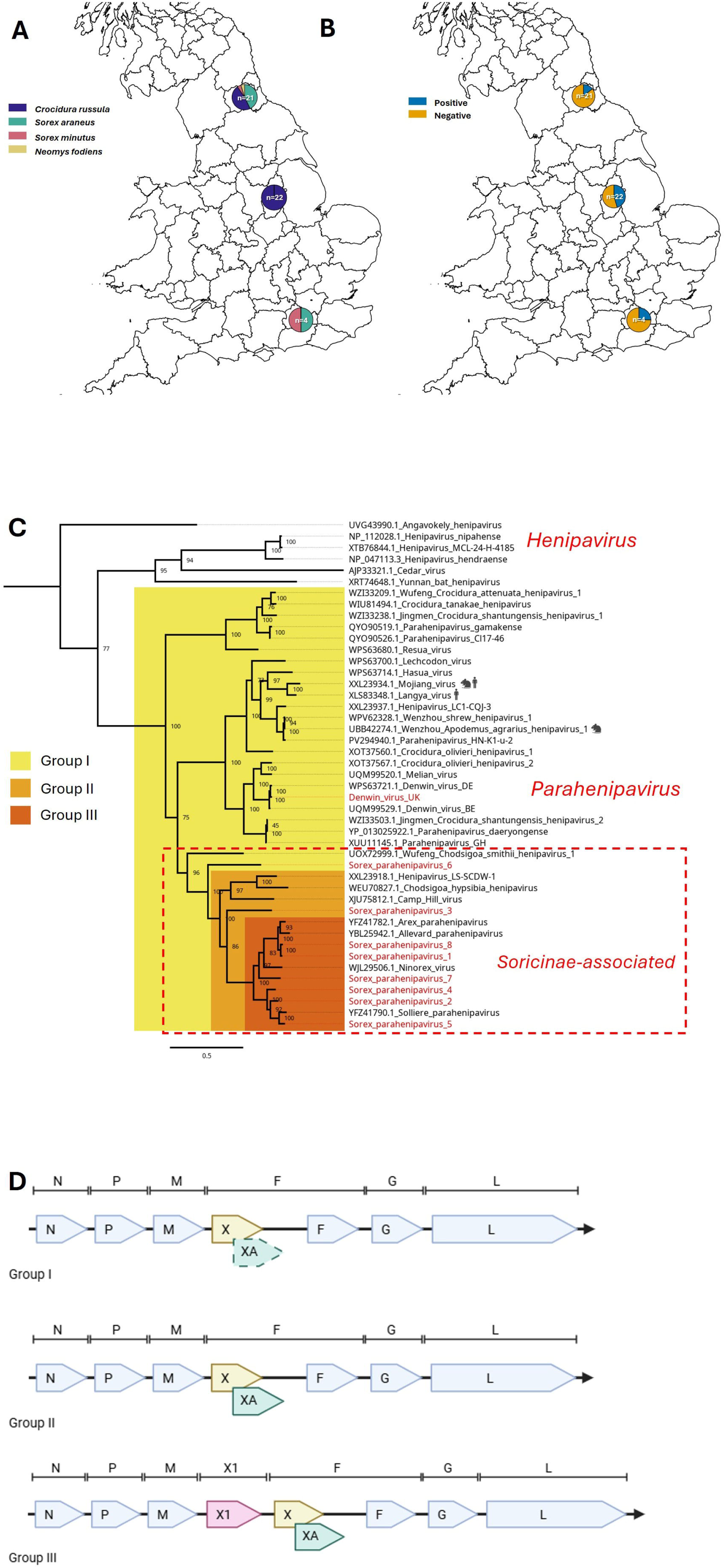
Identification of eight Parahenipavirus genomes characterises three genomic architectures. **A**) Species distribution sampled at three sites (Nottingham, Durham, Surrey) in England from 2023-25. B) Percentage of Parahenipavirus positive specimens at each sampling site. **C**) Maximum likelihood tree of henipavirus and parahenipavirus L protein amino acid sequences, model LG+F+I+G4, sequences produced in this study indicated in red, node labels represent bootstrap values; rooted against Respirovirus muris (cropped); sequences accessed 10^th^ October 2026 (GenBank). Coloured by genomic architecture group. **D**) Three genomic architectures of *Parahenipavirus*, balloon arrows indicate ORFs, hashed arrow indicates near-cognate initiation, bars indicate gene boundaries; genome/gene/ORF length not to scale.

Next generation sequencing (NGS) identified sequences taxonomically assessed as paramyxovirus in 14 of the 47 individuals sampled, present only in the kidneys. Of those, 11 were *C. russula* (n=11/32) and 3 were *S. araneus* (n=3/11). All sampling years and regions identified at least one positive individual. However, the mixed 2024 cohort returned no positive *S. araneus* individuals (n=0/6) (**Figure 1B**).

All identified sequences coding for L proteins, the viral RNA-dependent RNA polymerase (RdRp) complex, returned hits through BLASTp against known *PhV* species, with either Ninorex virus or Denwin virus as the top match. After clustering by sequence identity, a total of 9 unique viruses were identified, named Sorex PhV 1-8 (SPhV1-8) and Denwin virus UK (DewV-UK). With the exception of DewV-UK, all identified PhV sequences appeared to represent novel lineages.

Co-detection in *S. araneus* appeared to be very common, with all three positive individuals harbouring between 4-6 viruses (**Table 1**). Of note, SPhV1 and SPhV8 were co-detected twice despite their high similarity – thus we consider them co-circulating variants.

**Table 1.** Positivity matrix detailing the species, location, and sampling year of each positive specimen. Check marks indicate *Parahenipavirus* detection via next-generation sequencing.

| **Surrey** | **2023** |  |  |  |  |  |  |  |  | **2024** |  |  |  | **2025** |
| **Nottingham** | ***C. russula*** |  |  |  |  |  | ***S. araneus*** |  | ***C. russula*** |  |  |  |  | **S. araneus** |
| **Durham** | **10985** | **10986** | **10991** | **10992** | **10993** | **10994** | **11001** | **11004** | **11005** | **GWT15** | **GWT18** | **GWT19** | **GWT20** | **Cat3** |
|---|---|---|---|---|---|---|---|---|---|---|---|---|---|---|
| **SPhV-1** |  |  |  |  |  |  | ✓ | ✓ |  |  |  |  |  | ✓ |
| **SPhV-2** |  |  |  |  |  |  |  | ✓ |  |  |  |  |  |  |
| **SPhV-3** |  |  |  |  |  |  |  | ✓ |  |  |  |  |  |  |
| **SPhV-4** |  |  |  |  |  |  |  |  |  |  |  |  |  | ✓ |
| **SPhV-5** |  |  |  |  |  |  | ✓ | ✓ |  |  |  |  |  | ✓ |
| **SPhV-6** |  |  |  |  |  |  | ✓ |  |  |  |  |  |  | ✓ |
| **SPhV-7** |  |  |  |  |  |  | ✓ |  |  |  |  |  |  | ✓ |
| **SPhV-8** |  |  |  |  |  |  |  | ✓ |  |  |  |  |  | ✓ |
| **DewV/UK** | ✓ | ✓ | ✓ | ✓ | ✓ | ✓ |  |  | ✓ | ✓ | ✓ | ✓ | ✓ |  |

Phylogenetic analysis of the L protein reaffirmed the placement of these viruses among *PhV*, with SPhV1-8 clustering closely with other *Soricinae*-associated viruses, whereas DewV-UK clustered with Denwin virus and other *Crocidura*-associated viruses (**Figure 1C**).

Full coding sequences were recovered for all nine viruses, though the genomes are considered incomplete due to lack of adherence to the *Paramyxovirinae* rule of six (Kolakofsky, 2016; Kolakofsky et al., 1998).

Genome annotation confirmed previous observations that *PhV* encodes the canonical *Henipavirus* proteins (N, P/C, M, F, G, L) in addition to the uncharacterised X protein within the F-gene (**Figure 1D**). The X1 gene and associated ORF, first observed in Ninorex virus (Horemans et al., 2023), was absent in 2 of the 8 SPhVs (SPhV-3 and SPhV-6).

The F gene sequence analysis revealed a previously unrecognised short ORF (107 aa) overlapping the X-protein ORF. This ORF was present in all newly recovered genomes except SPhV-6 and was similarly identified in all publicly available *Soricinae*-associated *PhV* F gene sequences except *PhV chodisgoae*. As this ORF has not been previously described, we hereafter refer to it as the X-associated hypothetical protein, or XA.

Closer examination of SPhV-6, *P. chodsigoae* and *Crocudurinae*-associated *PhV* F-genes revealed a conserved CUG or UUG codon at the putative XA initiation region, resulting in the identification of a conserved near-cognate ORF syntenic and homologous to XA, indicating that this ORF is present in all known *PhV* genomes.

The identification of XA enabled the accessory gene organisation of *PhV* to be resolved into three discrete genomic architectures (**Figure 1D**) that correspond to L protein phylogenetic clades (**Figure 1C**). Group I viruses encode X together with a near-cognate XA ORF and lack the independently transcribed X1 gene. Group II viruses similarly lack X1 but are distinguished by transition of XA to a cognate AUG initiation codon. Group III viruses retain cognately initiated XA and are further characterised by acquisition of the independently transcribed X1 gene immediately upstream of F gene. Of note, the two *Soricinae*-associated Group I viruses, *P. chodsigoae* and SPhV-6, occupy intermediate lineages within the Group II/III dominated *Soricinae*-associated clade. Collectively, X, XA, and X1 are hereafter referred to as the accessory X locus, reflecting their conserved association and lineage-specific diversification.

On this basis, all subsequent comparative analyses were performed within this genomic architecture framework, allowing structural, sequence, and motif conservation within the accessory X locus to be interpreted in an evolutionary context.

### XA represents a structurally conserved accessory protein

The putative XA protein ranges between 93-116aa, and DeepTMHMM predicted an internal localisation for every available XA sequence [**Supplement 1**]. Analysis of all sequences through InterPro predicted no functional domains. Protein disorder prediction was carried out using the AIUPred webserver for a selection of representatives from all three groups: Mojiang virus and SPhV-6 (GI); Camp Hill virus and SPhV-3 (GII); Ninorex virus and SPhV-2 (GIII). AIUPred predicted low disorder propensity across the XA sequence [**Supplement 2**].

Structural predictions of the representative XA proteins were generated using AlphaFold3. In all instances, the structure of XA was predicted to be comprised of three alpha-helix coils, arranged in a bundle, linked by short regions of disorder (**Figure 2A-C**).

**Figure 2:**
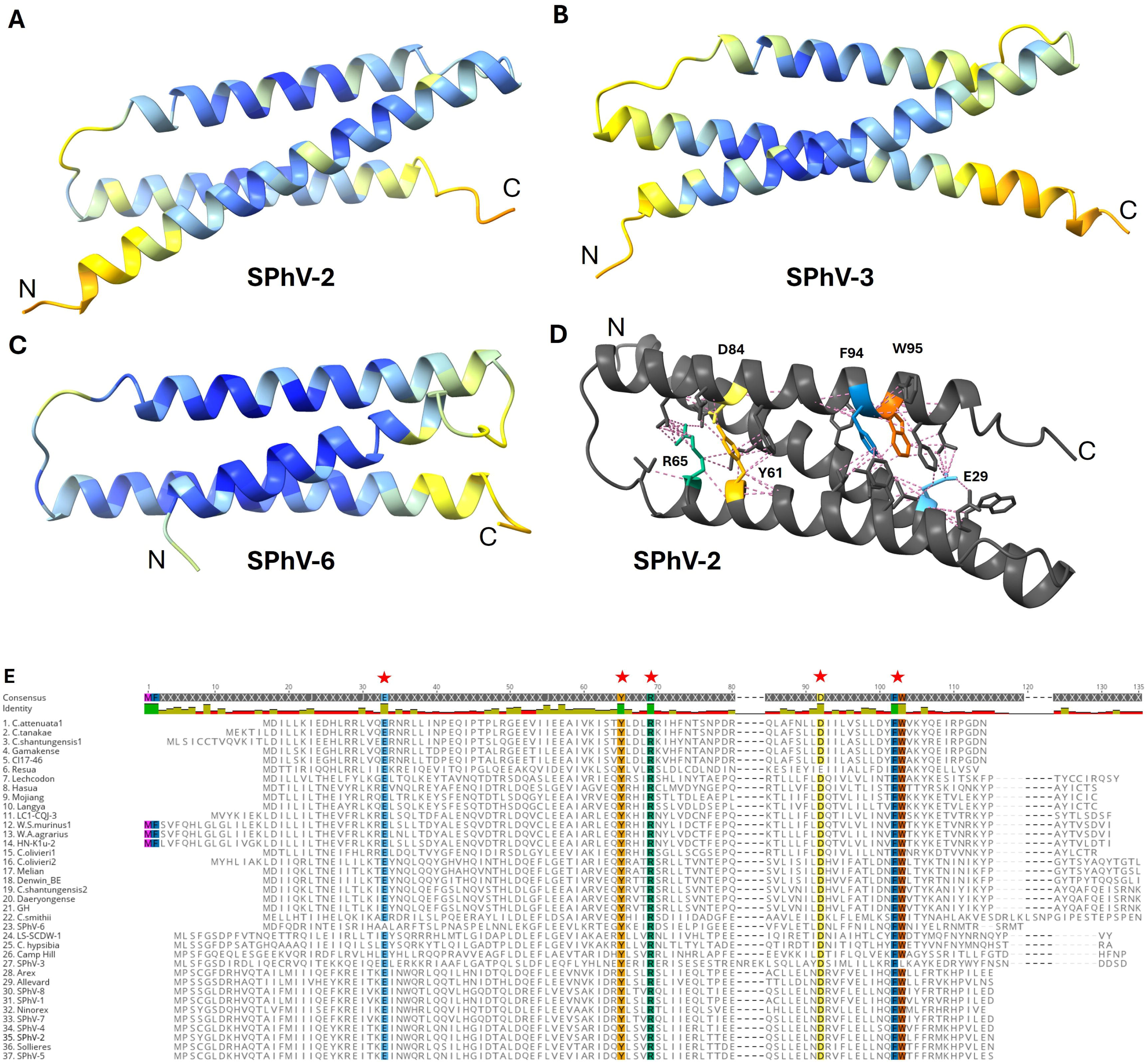
XA is structurally conserved. **A**) Alphafold3 structural prediction of SPhV-2 (Group III) XA protein, visualised in ChimeraX coloured by plDDT, confidence increases across an orange-yellow-blue gradient. **B**) Alphafold3 structural prediction of SPhV-3 (Group II) XA protein, visualised as prior. **C**) Alphafold3 structural prediction of SPhV-6 (Group I) XA protein, visualised as prior. **D**) Alphafold3 structural prediction of SPhV-2 (Group III) XA protein, visualised in ChimeraX; highly conserved residues (E29 sky blue, Y61 gold, R65 seafoam, D84 yellow, F94 blue, W95 orange) are visible and coloured with contacted residues visible and interactions coloured. **E**) Multiple sequence alignment of all available *Parahenipavirus* XA sequences, accessed 10^th^ October 2026, visualised in Geneious. Stars indicate highly conserved residues, coloured in accordance with Fig D.

Sequence alignment showed a low level of conservation for six universally or near-universally conserved residues across the sequences of all genomic architectures. These sequence features are predicted to be located at the internal interface between coils (**Figure 2D/E**).

Thus, the putative XA protein is predicted to be a short, internal protein of unknown function, comprised of a bundle of alpha-helix coils. Due to the lack of any obvious motifs or exposed surfaces containing conserved residues, no further analysis was undertaken.

### Lineage specific evolution of conserved tyrosine motifs identifies X as a candidate host-interaction protein

The putative X protein ranges between 95-153aa. DeepTMHMM predicted a single transmembrane helix in every available X sequence, with most sequences following an internal-transmembrane-external topology [**Supplement 1**]. However, six GI sequences were predicted in a reversed topology [**Supplement 3**]. Analysis of all sequences through InterPro predicted no functional domains. Disorder prediction was carried out using the AIUPred webserver for the previously selected representatives of the three genomic architectures. AIUPred predicted high disorder propensity at the N- and C-terminal tails of X, with disorder confidence diminishing across the predicted transmembrane domain [**Supplement 4**].

Structural predictions of the representative X proteins were generated using AlphaFold3. In all instances, structural predictions recapitulated the prediction of X as having N- and C-terminal disordered tails, with the transmembrane domain comprised of a singular alpha-helix coil (**Figure 3A-C**).

**Figure 3:**
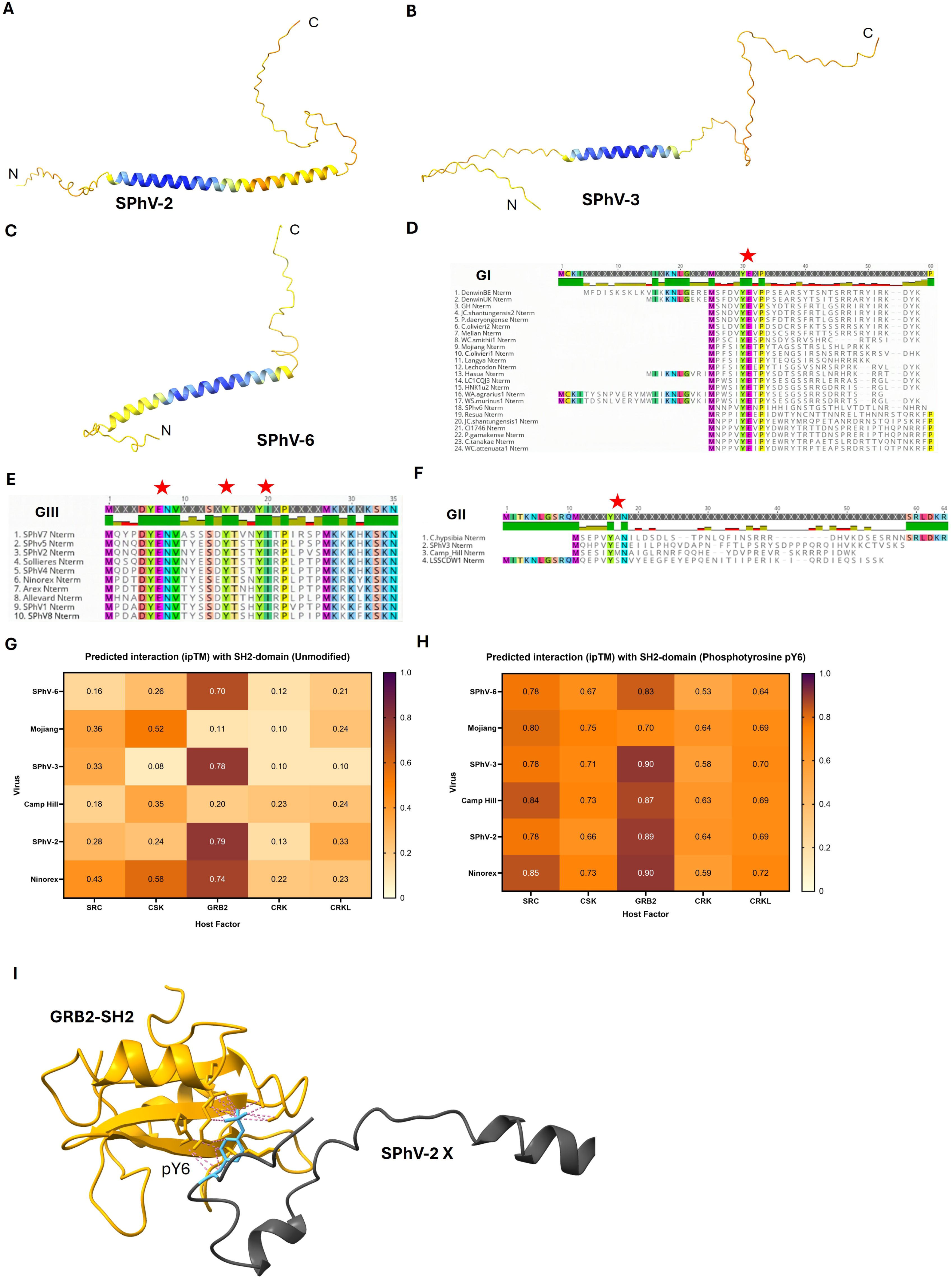
Lineage specific tyrosine motifs identify X as a candidate host-interaction protein. **A**) Alphafold3 structural prediction of SPhV-2 (GIII) X protein, visualised in ChimeraX coloured by plDDT, confidence increases across an orange-yellow-blue gradient. **B**) Alphafold3 structural prediction of SPhV-3 (GII) X protein, visualised as prior. **C**) Alphafold3 structural prediction of SPhV-6 (GI) X protein, visualised as prior. **D**) Multiple sequence alignment of all available Group I *Parahenipavirus* X sequences, accessed 10^th^ October 2026, visualised in Geneious. Stars indicate conserved tyrosine motifs. **E**) As prior; Group III sequences. **F**) As prior; Group II sequences. **G**) Heatmap showing predicted interaction scores (ipTM) from Alphafold3-multimer between representative X proteins and a selection of *Sorex araneus* SH2-domains; unmodified. **H**) As prior; with phosphotyrosine present at Y6. **I**) Alphafold3-multimer prediction of SPhV-2 X protein (grey) and the *Sorex araneus* GRB2 SH2-domain (gold) visualised in ChimeraX, pY6 highlighted sky blue, interacting with binding pocket.

Thus, the putative X protein is predicted to be a short, transmembrane protein of unknown function, comprised of a single alpha-helix coil spanning the membrane, with regions of disorder both internal and external to the membrane. The orientation of X remains unclear.

Despite substantial amino acid variance, sequence alignment revealed striking conservation of a single tyrosine residue within the N-terminal tail. The surrounding sequence diverges across groups, with a clear motif pattern emerging: YExP within GI, YxNx within GII, and YENV within GIII. Interestingly, GIII X proteins encode conserved clusters of two to three additional tyrosines at the N-terminus, which are absent in GI and GII X proteins (**Figure 3D-F**).

Both YxxP and YxNx are potential SH2-interaction motifs when the tyrosine residue is phosphorylated (Pawson, 2004), resembling those recognised by CT10 Regulator of Kinase (Crk) and Crk-like (CrkL) proteins (Cousens et al., 2026; Park et al., 2026), and Growth Factor Receptor-Bound Protein 2 (Grb2) (Di Fulvio et al., 2007) respectively.

Additionally, YENV is a known Grb2 SH2-interaction motif within the Focal Adhesion Kinase (FAK) protein (Schlaepfer et al., 1994). To assess the possibility of protein-protein interactions between the X protein and host SH2 domains, we used AlphaFold3-multimer predictions between our group of representative X proteins and the SH2 domains of *Sorex araneus* Src, CSK, Crk, CrkL, and Grb2 under unmodified and phosphotyrosine-modified conditions at the conserved tyrosine residue (**Figure 3G/H**). Across all representative X proteins, the Grb2 SH2 domain consistently localised to the conserved tyrosine motif regardless of phosphorylation (**Figure 3I**), with all but one complex returning a high-confidence ipTM score greater than 0.8, and most unmodified complexes returning moderate-confidence scores exceeding 0.7. Src also performed promisingly, with predicted complexes returning moderate-to-high confidence ipTM scores of 0.78-0.85 in the presence of phosphotyrosine – however, in the absence of phosphotyrosine the Src SH2 domain generally returned very low ipTM scores. CSK, Crk, and CrkL failed to produce any predicted complexes exceeding 0.8 ipTM under phosphorylated conditions.

These predictions suggest that X is a short, single-pass transmembrane protein comprised of a single alpha-helix coil spanning the membrane with disordered N- and C-termini. It may play a role in the manipulation of host SH2-domain containing proteins when phosphorylated.

### X1 represents a lineage-specific acquisition of a proline-rich candidate interaction module

X1, present only in GIII PhVs, ranges between 94-146aa and is encoded independently from X and XA. DeepTMHMM predicted an internal localisation for every available X1 sequence [**Supplement 1**]. Analysis of all sequences through InterPro predicted no functional domains. Disorder prediction was carried out using the AIUPred webserver, with high disorder propensity predicted across all available X1 sequences [**Supplement 5**].

Structural predictions of all available X1 proteins were generated using AlphaFold3. In all instances, structural predictions recapitulated the prediction of X1 as being intrinsically disordered, though some inconsistent low-confidence predictions of secondary-structure were observed (**Figure 4A**).

**Figure 4:**
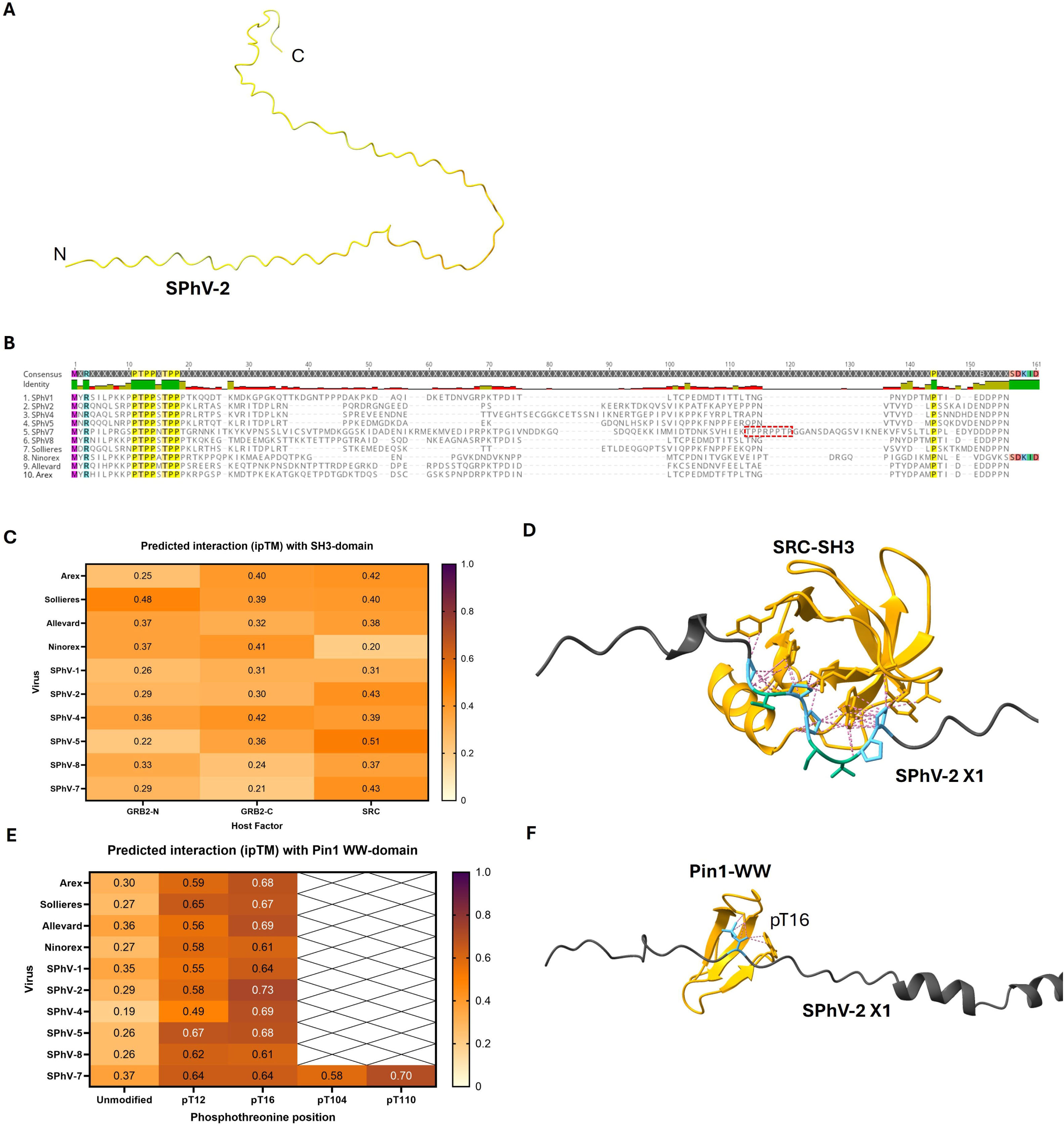
Proline-rich motifs may facilitate X1-host protein interaction. **A**) Alphafold3 structural prediction of SPhV-2 X1 protein, visualised in ChimeraX coloured by plDDT, confidence increases across an orange-yellow-blue gradient. **B**) Multiple sequence alignment of all available *Parahenipavirus* X1 sequences, accessed 10^th^ October 2026, visualised in Geneious. Highly conserved residues highlighted, additional SPhV-7 proline motif indicated. **C**) Heatmap showing predicted interaction scores (ipTM) from Alphafold3-multimer between all available X1 proteins (accessed 10^th^ October 2026) and a selection of *Sorex araneus* SH3-domains. **D**) Alphafold3-multimer prediction of SPhV-2 X1 protein (grey) and the *Sorex araneus* SRC SH3-domain (gold) visualised in ChimeraX, proline-rich motif coloured (proline sky blue, non-proline residues seafoam), interacting with binding pocket. **E**) Heatmap showing predicted interaction scores (ipTM) from Alphafold3-multimer between all available X1 proteins (accessed 10^th^ October 2026) and the *Sorex araneus* Pin1 WW-domain under varying phosphorylation states. **F**) Alphafold3-multimer prediction of SPhV-2 X1 protein (grey) and the *Sorex araneus* Pin1 WW-domain (gold) visualised in ChimeraX, pT16 highlighted sky blue, interacting with binding pocket resulting in a change in predicted X1 structure.

Sequence alignment revealed substantial amino acid variance across the X1 sequence, with the primary conserved element being a proline-rich region at the N-terminus, generally following a [K/R]PPTPP[S/A/M]TPPP motif (**Figure 4B**). SPhV-7 appeared to be a substantial outlier, with the equivalent sequence instead being GSPTPPNTPPT. However, SPhV-7 encodes the longest X1 protein and carries an upstream KTPPRPPTP sequence that may be equivalent.

These N-terminal polyproline regions appear to resemble viral short-linear interaction motifs (Davey et al., 2011). To assess potential interactions, the N-terminal polyproline motif and additional upstream SPhV-7 motif were interrogated using the Eukaryotic Linear Motif (ELM) webserver to identify potential interactions. Both motifs consistently resembled eukaryotic Class I SH3-interaction motifs, kinase substrates, and Pin1 WW-interaction motifs.

AlphaFold3-multimer was used to model potential interactions between X1 and host SH3-domains (**Figure 4C**). However, due to the lack of resemblance to any known SH3-interaction motifs, and the abundance of inconsistent or non-canonical interactions between SH3-domains and their ligands (Saksela & Permi, 2012; Teyra et al., 2017), we chose to only model interactions between X1 and the SH3-domains of Src and Grb2 due to their prior high-confidence interaction predictions with X. AlphaFold3-multimer predicted low confidence complexes between X1 and the SH3 domains of Grb2 and Src, with ipTM scores ranging from 0.2-0.51. However, AlphaFold3 consistently placed SH3 domains against the anticipated proline-rich motif (**Figure 4D**).

Due to consistent prediction of Pin1 WW-domain interaction at the conserved threonine-proline sites within the X1 proline-rich motif, and the additional SPhV-7 upstream motif, AlphaFold3-multimer was also used to model potential interactions between the WW-domain and the two conserved threonine-proline sites (T12/T16) under unmodified and phosphothreonine-modified conditions (**Figure 4E**). The additional threonine-proline sites upstream in SPhV-7 (T104/T110) were also tested. In the absence of phosphothreonine, the predicted complex scored between 0.19 and 0.36 ipTM, suggesting a lack of interaction. In the presence of phosphothreonine at T12, T16, and T104/110 in SPhV-7, the complex scored higher at 0.49-0.67, 0.61-0.73, 0.58, and 0.7 ipTM respectively, representing low-moderate confidence interactions. Of note, all complexes with the Pin1 WW-domain induced a low-confidence alpha helix structure in the X1 protein (**Figure 4F**).

These predictions suggest that X1 is a short, internal, intrinsically disordered protein of unknown function, with Pin1 and SH3-domains as promising potential ligands.

### Lineage-specific expansion of the *Parahenipavirus* F protein cytoplasmic tail is accompanied by diversification of putative trafficking motifs

In *Henipavirus*, F protein proteolytic cleavage is associated with clathrin-mediated endocytosis, facilitated by a Yxxϕ motif (where ϕ represents a bulky, hydrophobic residue) within the cytoplasmic tail that interacts with the C-terminus of the µ2 subunit of the host AP-2 complex (Diederich et al., 2008; Fischer et al., 2020; Johnston et al., 2017; Meulendyke et al., 2005; Navaratnarajah & Cattaneo, 2025; Traub, 2009).

However, most *PhV* sequences lack any such motif, though do possess conserved tyrosine motifs (Navaratnarajah & Cattaneo, 2025). Previous research has shown that mutagenesis from YRSL to ARSL in Hendra henipavirus results in the inhibition - but not total loss - of F protein endocytosis and cleavage (Meulendyke et al., 2005), with a similar phenotype observed in Mojiang PhV where YTQH is mutated to ATQH (Navaratnarajah & Cattaneo, 2025). This suggests that, despite an unconventional signal, PhVs still rely on tyrosine motifs to facilitate F protein cleavage through clathrin-mediated endocytosis.

Phylogenetic analysis of all available *PhV* F protein cytoplasmic tail sequences shows a similar topology to that of the L protein, with the GI-III lineages represented by separate clades. Closer inspection of *PhV* F protein cytoplasmic tail sequences reveals lineage specific motifs, and lineage-specific extension of the cytoplasmic tail. Specifically, GII and GIII PhVs encode a cytoplasmic tail of roughly 60aa, while GI PhVs typically encode a cytoplasmic tail of around 30 or 50aa. Interestingly, SPhV-6, the only known *Sorex*-associated GI *PhV*, encodes the longest cytoplasmic tail at 66aa. Furthermore, the extended cytoplasmic tail of GIII PhVs includes the only valid Yxxϕ motif among *PhV*, YGSV, that is universally conserved (**Figure 5A**).

**Figure 5:**
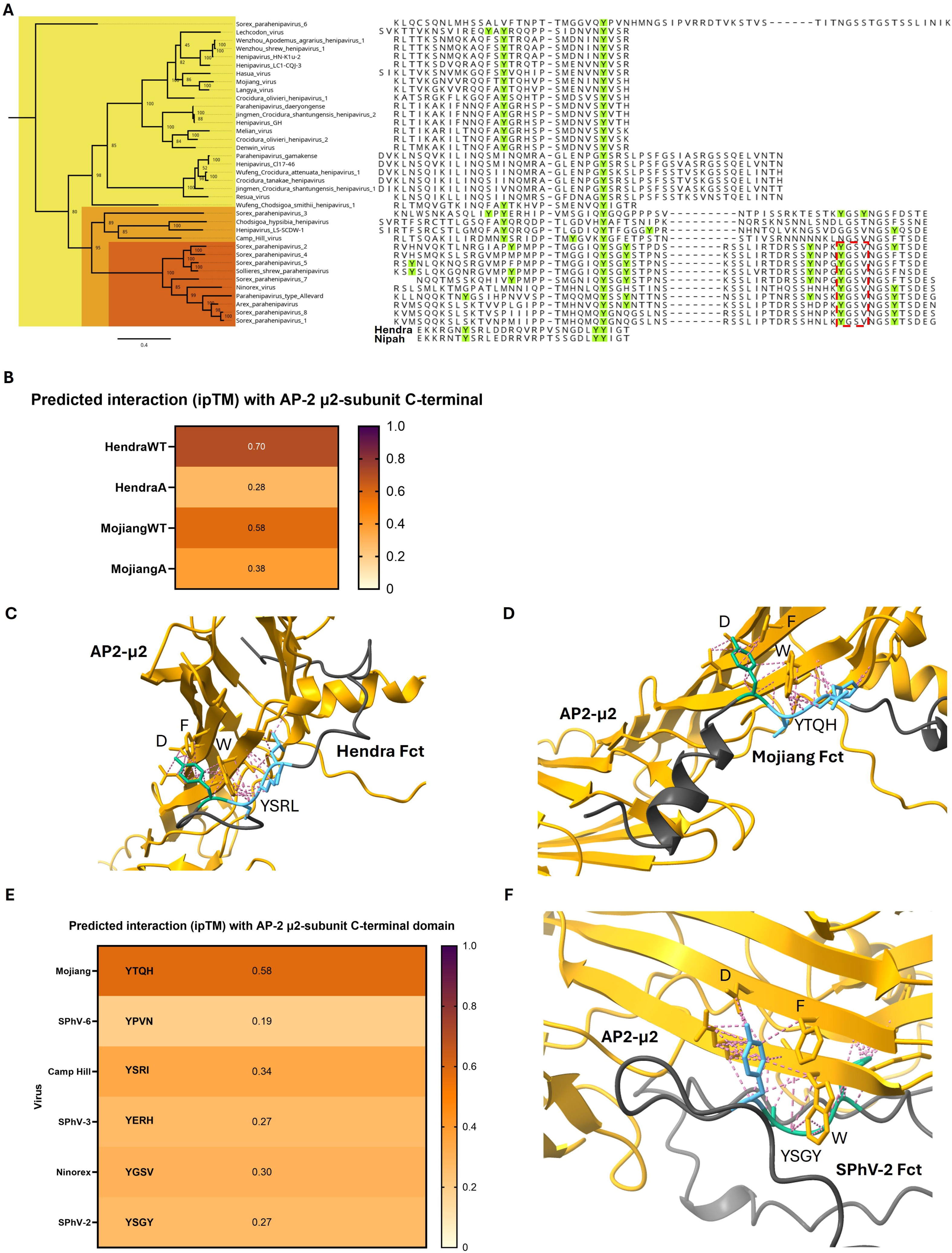
Lineage-specific expansion of the *Parahenipavirus* F protein cytoplasmic tail and diversification of putative trafficking motifs. **A**) Maximum likelihood tree of parahenipavirus F protein amino acid sequences, model LG+F+G4, node labels represent bootstrap values; rooted against Respirovirus muris (cropped), adjacent to multiple sequence alignment of all available *Parahenipavirus* F sequences, accessed 10^th^ October 2026 (GenBank), visualised in Geneious. All tyrosine residues highlighted. **B**) Heatmap showing predicted interaction scores (ipTM) from Alphafold3-multimer between Hendra virus and Mojiang virus F protein cytoplasmic tail (accessed 10^th^ October 2026) and the *Sorex araneus* AP-2 μ2-subunit C-terminal domain, under WT and Y>A mutagenesis of the cytoplasmic tail. **C**) Alphafold3-multimer prediction of Hendra virus F protein cytoplasmic tail (grey) and the *Sorex araneus* AP-2 μ2-subunit C-terminal domain (gold) visualised in ChimeraX, tyrosine coloured seafoam and other motif residues coloured sky blue, AP2-μ2 binding pocket residues labelled. **D**) Alphafold3-multimer prediction of Mojiang virus F protein cytoplasmic tail and the *Sorex araneus* AP-2 μ2-subunit C-terminal domain visualised as prior. **E**) Heatmap showing predicted interaction scores (ipTM) from Alphafold3-multimer between representative *Parahenipavirus* F protein cytoplasmic tails (accessed 24^th^ May 2026) and the *Sorex araneus* AP-2 μ2-subunit C-terminal domain. **F**) Alphafold3-multimer prediction of SPhV-2 F protein cytoplasmic tail and the *Sorex araneus* AP-2 μ2-subunit C-terminal domain visualised as prior.

We employed AlphaFold3-multimer to model the previously established F protein cytoplasmic tail mutagenesis experiments (Meulendyke et al., 2005; Navaratnarajah & Cattaneo, 2025) to assess their impact on AP-2 interaction by modelling complexes between unmodified and Y>A Hendra and Mojiang cytoplasmic tail and the AP-2 µ2-subunit C-terminal domain (**Figure 5B-D**). Hendra virus displayed a reduction from 0.7 to 0.28 ipTM when tyrosine was replaced by alanine. Mojiang showed a weaker predicted interaction of 0.58 ipTM, reduced to 0.38 ipTM when tyrosine was replaced with alanine.

To assess the predicted interactions between *PhV* F protein cytoplasmic tail and AP-2 we then tested our previously selected representatives under normal conditions against the AP-2 µ2-subunit C-terminal domain. Predicted interactions were consistently low, ranging from 0.19-0.58 ipTM, with Mojiang virus predicted highest (**Figure 5E**). The AP-2 µ2-subunit C-terminal domain binding pocket consistently localised at the expected C-terminal tyrosine motif, except in the case of Group III viruses where the binding pocket localised at varying candidate tyrosine motifs across models (**Figure 5F**).

### Progressive diversification of the accessory X locus parallels *Parahenipavirus* evolution

To contextualise the sequence and structural features identified in this study, the major characteristics of the accessory X locus were mapped onto the L-protein phylogeny of *PhV* (**Figure 6A**). This analysis revealed that changes in accessory gene content, conserved sequence motifs, and F protein cytoplasmic tail architecture were closely associated with the lineage divisions within *PhV*.

**Figure 6:**
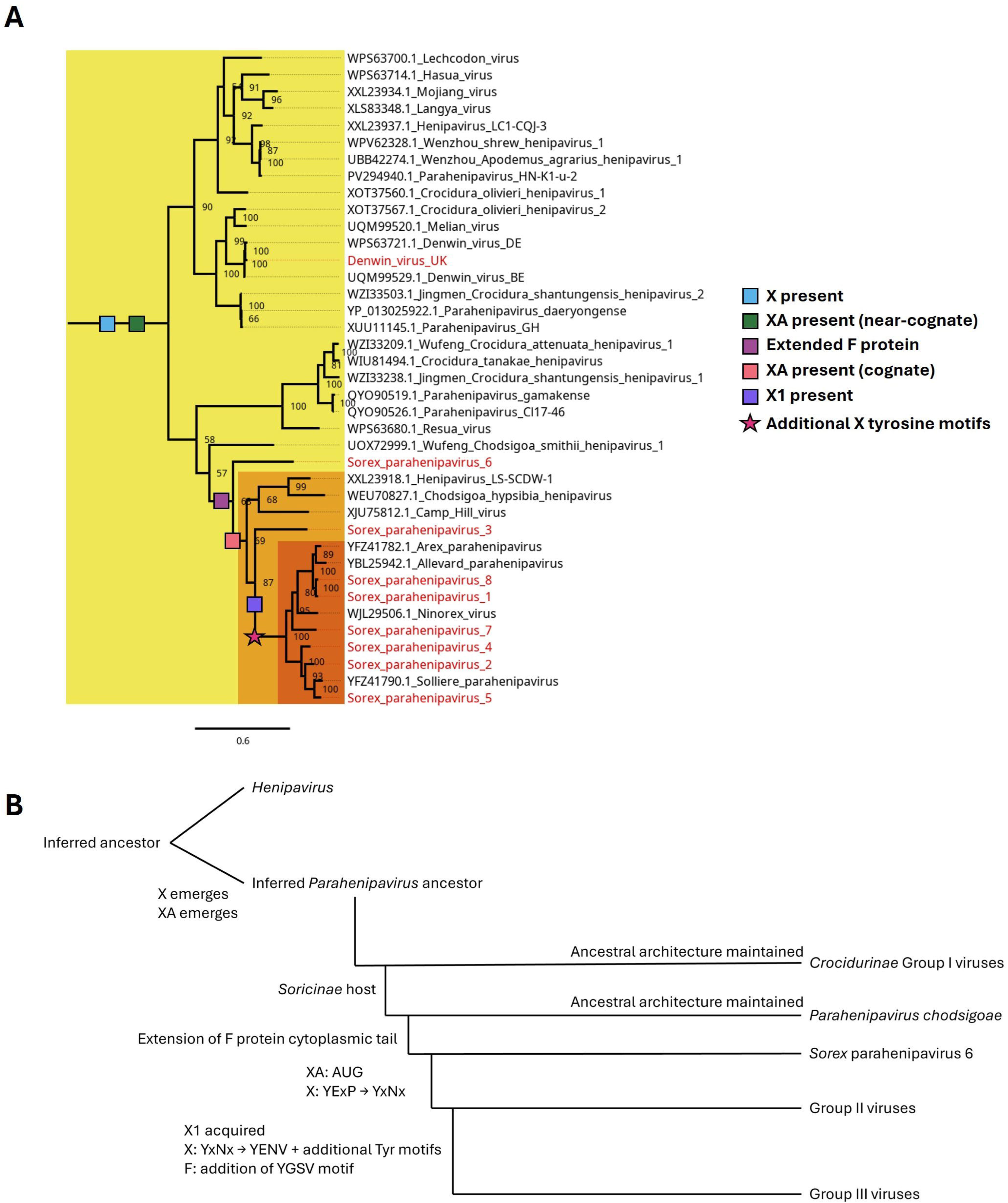
Progressive diversification of the accessory X locus parallels *Parahenipavirus* evolution. **A**) L protein phylogenetic tree (as shown in Figure 1), annotated with key divergences of the accessory X locus and F protein. **B**) Cartoon demonstrating the hypothesised model of accessory X locus evolution and diversification.

The inferred ancestral *PhV* genome is characterised by the presence of the putative X protein (encoding a conserved N-terminal YExP motif), the newly identified overlapping XA ORF (initiated from a near-cognate codon) and an F protein cytoplasmic tail of similar length to *Henipavirus* with a conserved non-Yxxϕ tyrosine motif. These features are associated with Group I PhVs.

Mapping of lineage-specific characteristics identified a series of progressive innovations associated within the *Soricinae*-associated sub-lineage. Two Group I viruses have been identified in *Soricinae* hosts, namely Wufeng *Chodsigoa smithii* henipavirus 1 (*P. chodsigoae*) and SPhV-6. *P. chodsigoae*, that retain the theoretically ancestral features of Group I. Only SPhV-6 encodes an extended F protein cytoplasmic tail while otherwise retaining the Group I accessory genome architecture.

The Group II lineage is defined by the transition of XA from near-cognate to cognate initiation together with the replacement of the N-terminal conserved tyrosine motif of X from YExP to YxNx. Group III viruses are further distinguished by the acquisition of the independent X1 gene upstream of F protein, stabilisation of a conserved N-terminal YENV motif alongside the appearance of additional conserved motifs in X, and further diversification of the elongated F protein cytoplasmic tail, which is characterised by the emergence of a conserved YGSV motif.

Collectively, these observations support a model of progressive diversification of the accessory X locus during *PhV* evolution, particularly within the *Soricinae-*associated sub-lineage. Successive changes in accessory gene-repertoire, ORF initiation codons and conserved cytoplasmic motifs coincide with lineage-specific remodelling of both the X and the F protein cytoplasmic tail (**Figure 6B**, **Table 2**).

**Table 2.** Tabular representation of key *Parahenipavirus* evolutionary divergences.

|  | **Inferred *Paramyxoviridae* Ancestor** | **Group I *Parahenipavirus***<br>***(excl. SPhV-6)*** | **SPhV-6** | **Group II *Parahenipavirus*** | **Group III *Parahenipavirus*** |
|---|---|---|---|---|---|
| **F protein tail** | Short, YSRL present | Short, YSRL absent | Elongated, YSRL absent | Elongated, YSRL absent | Elongated, YSRL absent |
| **X ORF** | Absent | YExP motif | YExP motif | YxNx motif | YENV motif, additional YTxx and YIxP motifs |
| **XA ORF** | Absent | Near-cognate | Near-cognate | Cognate | Cognate |
| **X1 gene** | Absent | Absent | Absent | Absent | Present |

## MATERIALS/METHODS

### Sample collection

Sampling sites were selected in suitably accessible regions in which *C. russula* had been previously identified. Between 4 and 60 Longworth traps were laid at each site, using bird seed and casters (blowfly pupae) as bait. Traps remained at each site for 1-4 nights and examined at least once per 12 hours. Specimens were humanely euthanised by cervical dislocation. All operatives were appropriately trained in accordance with the Natural England general licence. Additional specimens were sourced from Surrey, kindly provided *post mortem* after capture by domestic cats.

### Nucleic acid extraction

Carcasses remained either frozen or chilled by dry ice in transit and processed at the Animal and Plant Health Agency Weybridge. Brain, lung, heart, liver, kidney, spleen, intestine, and cervical lymph nodes were harvested and stored in 1M PBS at -80°C. Tissue homogenisation was carried out using a 5mm steel bead and the Fisherbrand^TM^ bead mill 24 (Fisher Scientific). Total nucleic acid extraction was performed on the crude homogenate using the MagMax Total Nucleic Acid Extraction kit on the Kingfisher platform (both Thermo Fisher Scientific), eluted into 90µl of extraction buffer and stored at -80°C.

### cDNA synthesis

In preparation for NGS, cDNA synthesis was performed as previously described (Briggs et al., 2026). In brief: first strand synthesis was carried out using Superscript IV (Thermo Fisher Scientific), followed by second strand synthesis using NEBNext Ultra II (New England Biosciences). cDNA was purified using Ampure XP magnetic beads (Beckman Coulter) and eluted into 10mM Tris (pH 7.5).

Samples intended for Oxford Nanopore sequencing were concentrated and amplified as previously described (Lewandowski et al., 2019). In brief: total nucleic acid was treated with Turbo DNase (Thermo Fisher Scientific) and concentrated using the RNA Clean & Concentrator-5 kit (Zymo Research); randomly amplified cDNA was then prepared using the sequence-independent single-primer amplification approach (SISPA) (Reyes & Kim, 1991).

### Next generation sequencing

DNA concentration was analysed using a Fluostar Omega Plate reader (BMG Labtech) using QuantiFluor (Promega) in accordance with manufacturer’s instructions. Sample concentrations were then normalised to 0.2-1ng/µl. Library preparation was performed using the Nextera XT kit (Illumina) and sequenced using the NextSeq platform, producing 2x150 base pair paired-end reads.

### Oxford Nanopore sequencing

Sequencing libraries were prepared using the Native Barcoding Kit (Oxford Nanopore Technologies) and sequenced using a GridION Mk1 (Oxford Nanopore Technologies), in accordance with manufacturer’s instructions. Basecalling, filtering, and adapter-trimming was performed using the proprietary Dorado software (Oxford Nanopore Technologies).

### Next generation sequence assembly

Raw fastq files produced by Illumina sequencing were quality controlled using FastP v0.23.4 (Chen et al., 2018), with automatic adapter detection, a minimum length threshold of 31, and a phred score threshold of 4.

Quality controlled reads were taxonomically classified using Kraken2 v2.17.1 (Wood et al., 2019) at a confidence threshold of 0.1 and subsequently visualised using Krona v2.7 (Ondov et al., 2011). Putative bacterial and bacteriophage reads were filtered using KrakenTools v1.2 (Lu et al., 2022).

Filtered reads were aligned to the host (or nearest available) genome using BWA-MEM v0.7.19 (Li & Durbin, 2009), with unaligned reads extracted using SAMtools v1.23 (Li et al., 2009).

*De novo* assembly was performed using metaSPAdes v4.2.0 (Nurk et al., 2017) at kmer lengths of 21, 41, 71, 101, and 127, using otherwise default settings. The draft assembly was then scaffolded using Lilypad v39 (Bushnell, 2014).

### Oxford Nanopore sequence assembly

Quality controlled reads were aligned to the Lamba genome using Minimap2 v2.30 (Li, 2018) to identify the presence of the positive DNA control. Unaligned reads were then filtered using SAMtools.

Lambda-removed reads were aligned to the appropriate host genome using Minimap2, with unaligned reads filtered using SAMtools.

A hybrid *de novo* assembly was performed using metaSPAdes, using the processed ONT reads and their corresponding Illumina reads at kmer lengths of 21, 41, 71, 101, and 127, using otherwise default settings.

The draft assembly was then polished using Medaka v2.0.1 (Oxford Nanopore Technologies), following by short-read polishing with polypolish v0.6.1 (Wick & Holt, 2022), both using default settings.

### Sequence analysis

Putative viral contigs were identified using ViralVerify v1.1 (Antipov et al., 2020; Eddy, 2011; Hyatt et al., 2010), utilising a custom blastn (Camacho et al., 2009) database containing all NCBI ref-seq viral genomes (accessed 24^th^ March 2024), and the Pfam-A Hidden Markov Model database (accessed 9^th^ June 2023) (Paysan-Lafosse et al., 2025). Contigs with blast hits to paramyxoviruses or apparent paramyxovirus protein predictions by HMM were selected for further analysis.

L protein sequences were clustered using MMseqs2 (Steinegger & Soding, 2018) with a cutoff of 0.98 to eliminate redundancy.

Putative paramyxovirus sequences were annotated using Geneious Prime v2025.1.2. Open reading frames (ORFs) were predicted at a threshold of 250 nucleotides, selected due to the previously reported 297nt length of the *PhV* X1 ORF (Horemans et al., 2023). ORF product identity was confirmed using blastp against the nr-clustered database (NCBI, accessed January 2026). Gene start/stop sites were annotated manually by identification of conserved motifs.

### Phylogeny

Sequence alignment was performed using MAFFT v7.505 (Katoh et al., 2002) with default settings. Maximum likelihood trees were generated using IQTREE2 v2.0.7 (Minh et al., 2020) with automatic model selection and 1000 ultrafast bootstrap replicates.

Generated trees were visualised with FigTree v1.4.4 (Rambaut, 2018). Representative amino acid sequences acquired from GenBank, partial sequences excluded (accessed 24^th^ May 2026). Due to the recency of all *PhV* sequences, time-resolved trees were considered non-viable.

### Protein analysis

Transmembrane domains were predicted using the DeepTMHMM 1.0 webserver (Hallgren et al., 2022). Disorder was predicted using the AIUPred webserver (Erdos & Dosztanyi, 2024). Structural predictions were generated using the AlphaFold3 webserver (Abramson et al., 2024), with custom alignments used for *PhV* protein sequences – custom MSAs were generated using Mafft and HHsuite v3.3.0 (Steinegger et al., 2019). Functional prediction/motif analysis was performed using the InterPro (Blum et al., 2026) and Eukaryotic Linear Motif (ELM) (Kumar et al., 2024) webservers (accessed June 2026).

## Discussion

This study substantially expands our current understanding of the genomic diversity and accessory genome organisation of *PhV* through the recovery of eight novel genomes from an underrepresented Soricinae-associated lineage. It thereby provides a revised framework for interpreting *PhV* evolution and comparative genomics.

The data shown form part of a broader investigation into the viromes of native British shrews and the invasive greater white-toothed shrew (*C. russula*). Native to continental Europe and North Africa, *C. russula* has established invasive populations in both Ireland and England, where its expansion has prompted considerable ecological concern (McDevitt et al., 2014; Nally et al., 2016; Smith et al., 2025). In Ireland, invasion by *C. russula* has been associated with a decline in native shrew populations, raising questions about the ecological and microbiological consequences of its introduction (McDevitt et al., 2014; Nally et al., 2016). Although the role of infectious agents remains uncertain, invasive species represent potential vehicles for pathogen introduction and altered transmission dynamics, providing a strong impetus for comparative virome surveillance of native and invasive shrew communities (Rua et al., 2011). In the present study, PhV was detected in both native *S. araneus* and invasive *C. russula.* However, the available data do not establish viral spillover of *PhV* between these host species or determine when and how Denwin virus established in the UK.

Shrews are increasingly recognised as important reservoirs of mammalian viruses. (Gong et al., 2024) However, metagenomic data from many geographic regions globally are lacking and many shrew-associated viral genomes remain uncharacterised and lack taxonomic assignment. The recovery of multiple novel *PhV* genomes from only three positive *S. araneus* individuals highlights both the substantial viral diversity that remains unsampled and demonstrates the value of wildlife surveillance in expanding our understanding of poorly characterised viral groups.

Despite its close evolutionary relationship to the zoonotic henipaviruses, *PhV* remains one of the least studied genera among soricid-associated paramyxoviruses. While the biology of Hendra and Nipah virus have been extensively investigated (Hantabal et al., 2026), comparatively little is known regarding the molecular biology, host interactions, or evolutionary history of PhVs beyond basic genome organisation. Although a substantial number of *PhV* genomes are now available, the overwhelming majority originate from *Crocidurinae* spp., with comparatively few genomes recovered from members of the subfamily *Soricinae -* previous comparative analyses have consequently relied on a small number of *Soricinae*-associated genomes (Horemans et al., 2023; Navaratnarajah & Cattaneo, 2025). The additional *Soricinae*-associated genomes assembled here provide an opportunity to examine *PhV* genomic diversity and accessory gene evolution across a broader range of host-associated lineages.

A notable finding of the present study was the identification of the previously overlooked XA ORF within the F gene, expanding the known accessory gene repertoire of *PhV*. Although overlapping ORFs are common in RNA viruses and frequently encode accessory proteins involved in host adaptation or immune modulation, their identification remains challenging (Pavesi, 2021). Consistent with this, XA appears to have remained unrecognised despite being conserved throughout all currently available *PhV* F gene sequences – likely due to its short length and high frequency of near-cognate initiation codons (Ho et al., 2021). Collectively, X, XA, and X1 define what we propose to call the accessory X locus, a genomic region that has undergone extensive lineage-specific diversification throughout *PhV* evolution.

Sequence and structural analyses suggest that XA encodes a small, predominantly α-helical hypothetical protein with relatively limited primary sequence conservation.

Conservation is largely restricted to six residues spaced across the sequence, and no recognised domains or homologous proteins were identified. Whether these conserved residues represent functional or structural constraints remains experimentally unclear, though structural predictions place them within the centre of the helix bundle, suggesting a possible contribution to structural stability. Nevertheless, the preservation of the overlapping reading frame, predicted structure, and conserved sequence features across divergent *PhV* lineages is consistent with XA having been maintained under evolutionary constraint, rather than representing a fortuitous coding sequence. Whether XA is translated during infection, and what biological function it might perform, remains to be determined experimentally.

Recognition of XA also enabled the accessory gene organisation of *PhV* to be resolved into three discrete genomic architectures that closely mirror to the major clades in the L protein phylogeny. This association suggests that diversification of the accessory X locus has accompanied the evolutionary diversification of the genus, rather than representing sporadic gains and losses of individual accessory elements.

Particularly informative are the two Group I viruses occupying the predominantly Group II and III *Soricinae*-associated lineage. One *Soricinae*-associated virus (*P. chodisogae*) retains the ancestral short F protein cytoplasmic tail and near cognate XA-initiation despite its phylogenetic placement, whereas SPhV-6 possessed the elongated F protein cytoplasmic tail characteristic of the derived lineages while otherwise maintaining the ancestral Group I accessory genome architecture. These intermediate character states suggest that the genomic features defining Groups II and III may have accumulated progressively rather than arising simultaneously. Although the precise order of these events cannot be inferred from the available phylogeny alone, the observed pattern supports a model of stepwise diversification of the accessory X locus during adaptation to *Soricinae* hosts. Additional sampling of *Soricinae*-associated PhVs, particularly from *Sorex, Blarina,* and *Chodisgoa* species, will be important for determining whether the three genomic architectures described here represent discrete evolutionary lineages or form part of a broader continuum of diversification.

In contrast to XA, both X and X1 exhibit characteristics typical of viral accessory proteins that function through short linear interaction motifs potentially embedded within intrinsically disordered regions, rather than highly conserved globular domains. Such protein architectures are common among viral proteins that interact with host signalling and trafficking machinery, where intrinsic disorder permits the evolution of multiple low-affinity binding motifs while maintaining considerable sequence flexibility (Davey et al., 2011).

The X protein exhibits striking lineage-specific conservation of N-terminal tyrosine-containing motifs. Although the surrounding sequence differs between genomic architectures, each group retains a conserved tyrosine residue at an equivalent location within the cytoplasmic tail. These observations are suggestive of selective pressure to maintain tyrosine-dependent signalling as well as progressive remodelling during *PhV* evolution. The conservation of this residue raises the possibility that it contributes to a shared functional property, while the surrounding lineage-specific sequence changes may influence the nature or specificity of potential host interactions.

Our AlphaFold3 multimer analyses provide computational support for this hypothesis. Across representative viruses from each genomic architecture, modelling of phosphorylation of the conserved tyrosine consistently increased predicted interaction confidence with host SH2 domains, most notably Grb2. In contrast, unphosphorylated sequences generally failed to localise the SH2 binding pocket to the conserved tyrosine motif. While these observations should not be interpreted as evidence of a physiological interaction, they support the hypothesis that the tyrosine functions as a phosphotyrosine-dependent interaction site (Pawson, 2004). Interestingly, Grb2 produced the highest-confidence predictions irrespective of whether the surrounding sequence more closely resembled canonical Grb2 or Crk-family recognition motifs. This suggests that the lineage-specific motifs identified here may not conform strictly to established host-interaction motifs. Such variation is plausible given that SH2 domain specificity is influenced by residues beyond the minimal consensus motif, and that viral proteins frequently exploit non-canonical interaction sequences (Pagano et al., 2013).

Similarly, X1 lacks identifiable conserved domains but contains an unusually conserved proline-rich N-terminus region. Predictions using the Eukaryotic Linear Motif resource identified overlapping matches to several proline-dependent interaction motifs, include candidate SH3- and WW-domain binding sites (Macias et al., 2002; Mayer, 2001; Smet et al., 2005). The conservation of threonine-proline residues also raises the possibility of regulation by proline-directed kinases (Hall & Vulliet, 1991; Kemp & Pearson, 1990).

Although these predictions remain speculative, the remarkable conservation of this motif across all currently available X1 sequences suggest that it represents the principal functional constraint acting on the protein. Whether this reflects recruitment of SH3- or WW-domain-containing host proteins, phosphorylation dependent regulation, or a combination of both will require experimental investigation.

Taken together, these findings support a model in which diversification of the accessory X locus has been accompanied not by the evolution of new globular protein domains, but by the emergence and remodelling of conserved linear interaction motifs. Such a strategy would be consistent with that employed by numerous RNA virus accessory proteins, allowing host interaction networks to rapidly evolve while maintaining a compact genome organisation (Davey et al., 2011). Although the specific host factors remain to be established, the lineage-specific conservation observed within X and the remarkable preservation of the X1 proline-rich motif provide clear, experimentally testable hypotheses for future functional studies.

In addition to diversification of the accessory X locus, the present study identified substantial lineage-specific variation within the F protein cytoplasmic tail. Previous studies have noted that, unlike the canonical Yxxϕ AP-2 sorting motifs (Traub, 2009) present in henipaviruses (Johnston et al., 2017; Meulendyke et al., 2005), PhVs instead encode more divergent tyrosine-containing motifs while nevertheless retaining an apparent requirement for the conserved tyrosine residue during F protein maturation (Navaratnarajah & Cattaneo, 2025). In Mojiang virus, substitution of this residue appears to abolish intracellular cleavage of the F protein despite the surrounding sequence lacking a canonical Yxxϕ consensus (Navaratnarajah & Cattaneo, 2025), suggesting that *PhV* F proteins utilise a trafficking mechanism that remains dependent upon the conserved tyrosine but may differ from that employed by the better characterised henipaviruses. AlphaFold3 modelling successfully recapitulated experimental observations (Meulendyke et al., 2005) for Hendra virus, with mutation of the canonical AP-2 sorting motif markedly reducing the predicted interaction with the AP-2 µ2 subunit, consecutively leading to reduced cleavage and maturation. In contrast, all *PhV* F proteins examined exhibited comparatively weak predicted interactions. While these predictions should not be interpreted as evidence against AP-2 involvement, they are consistent with the general absence of canonical Yxxϕ motifs throughout the genus and raise the possibility that that *PhV* F protein trafficking differs from the mechanism characterised in *Henipavirus*. Given that mutation of the conserved tyrosine nevertheless abolishes F protein processing in Mojiang virus (Navaratnarajah & Cattaneo, 2025), it remains possible that recognition of the cytoplasmic tail is mediated through non-canonical AP-2 interactions, alternative clathrin-associated adaptor proteins, or accessory viral factors that were not represented in the structural models examined here.

An intriguing observation arising from this study is that diversification of the F protein cytoplasmic tail closely parallels evolution of the accessory X locus. Group II and III viruses possess substantially elongated cytoplasmic tails relative to most Group I viruses and encode additional tyrosine-containing motifs, including the conserved YGSV motif characteristic of Group III. Mapping these features onto the L protein phylogeny further identified SPhV-6 as an intermediate lineage, possessing the elongated cytoplasmic tail while otherwise retaining the ancestral Group I accessory genome architecture. This combination suggests that changes in F-protein tail architecture and accessory gene organisation did not necessarily occur simultaneously.

Acquisition of cognately initiated XA and remodelling of X (which are both encoded within the F gene) alongside extension of the F protein and subsequent emergence of X1, occur within the same evolutionary framework, suggesting that these features may not have evolved independently. Although no functional relationship can currently be inferred, the coincident evolution of multiple putative host-interaction motifs within adjacent accessory proteins raises the possibility that intracellular trafficking and host adaptor recruitment have been recurrent targets of adaptation during *PhV* evolution, accompanying the diversification of the predominantly *Soricinae*-associated lineage. Experimental validation of the accessory proteins, together with identification of the host factors responsible for F protein trafficking, will therefore be essential for determining whether these evolutionary patterns represent coordinated functional innovation.

### Conclusions and future perspectives

Collectively, the findings presented here substantially expand current understanding of the genomic diversity and genome organisation of *PhV.* Through the recovery of eight novel genomes from an underrepresented *Soricinae*-associated lineage, we demonstrate that the genus possesses a more complex and evolutionarily dynamic accessory repertoire than previously recognised. The discovery of the conserved XA ORF, together with the identification of three discrete accessory X locus architectures and lineage-specific remodelling of the X protein and the F protein cytoplasmic tail, provides a revised framework for interpreting *PhV* evolution and comparative genomics.

At present, however, the biology of the accessory X locus remains almost entirely unexplored – only limited structural prediction has been carried out for X (Thomas, 2025). Unlike the extensively characterised P/V/C accessory proteins of many paramyxoviruses (Kim et al., 2026; Wang et al., 2021), no experimental studies have yet confirmed expression of X, XA, or X1, and consequently even their existence as proteins remains inferred solely from comparative genomics. The remarkable conservation of these open reading frames, together with the preservation of lineage-specific features and motifs across divergent viruses, suggests that they have been maintained under selective pressure. Further study will be required to elucidate whether proteins are expressed from these ORFs during infection, their intracellular localisation, and their biological functions.

The computational analyses presented here identify several experimentally tractable hypotheses. The conserved tyrosine motifs within X, the highly conserved proline-rich motif of X1, and the conserved predicted structure of XA provide obvious targets for mutagenesis and interaction studies. Likewise, expression of the hypothetical accessory proteins in cell culture, determination of their intracellular localisation, and unbiased identification of host interaction partners would represent important first steps towards understanding their contribution to the *PhV* replication cycle. Given the coordinated evolution of the accessory X locus with remodelling of the F protein cytoplasmic tail, particular attention should be directed towards pathways involved in intracellular trafficking and host adaptor protein recruitment.

More broadly, this study demonstrates the value of expanded wildlife surveillance for revealing evolutionary features that would otherwise remain obscured by limited geographic and taxonomic sampling. The additional *Soricinae*-associated genomes reported here not only extend the known geographic distribution of *PhV* to the United Kingdom but also provide sufficient comparative resolution to uncover previously unrecognised accessory genes and lineage-specific genomic innovations. Continued surveillance across the diversity of shrew hosts, coupled with experimental investigation of the accessory X locus, will be essential for understanding how these unique proteins contribute to the biology and evolution of this intriguing but poorly characterised genus. The accessory genome architectures, divergent F protein cytoplasmic tails, and apparent reliance on non-canonical trafficking motifs identified here further emphasise that PhVs have evolved molecular strategies distinct from those of the closely related henipaviruses, highlighting the need to study them as a biologically distinct lineage rather than simply *Henipa*-like viruses.

## Acknowledgments

We would like to thank the Central Sequencing Unit at APHA. We would also like to thank our feline assistants Cleo and Ptolly for their diligent sample collection in Surrey.

## Author contributions

Manuscript first draft: DM; Investigations: DM, TB, JAC, ALS, DJ, MB, DH, CG, GS, YKG, LMM, MS; Study design and analysis: DM, LMM, GS, MS; Project management / supervision: MS; Manuscript review and edit: all authors.

## Data and resource availability

All relevant data and details of resources can be found within the article and its supplementary information. The sequence data generated in this study are accessible on NCBI under accessions QB505845-QB505853.

## Ethics statement

The authors confirm that the ethical policies of the journal, as noted on the journal’s author guidelines page, have been adhered to.

