## Supplemental figures for "FIRST REPORT OF *PARAHENIPAVIRUS* IN THE UNITED KINGDOM IDENTIFIES A PREVIOUSLY OVERLOOKED OPEN READING FRAME AND REVEALS STEPWISE DIVERSIFICATION OF GENE CONTENT"

| Protein | Type | TM Helix | Signal | Inside | Outside |
| --- | --- | --- | --- | --- | --- |
| XA | Glob | 0 | 0 | 37 | 0 |
| X | TM | 37 | 0 | 37 | 37 |
| X1 | Glob | 0 | 0 | 10 | 0 |

**Supplement 1 –** DeepTMHMM summary for each putative protein

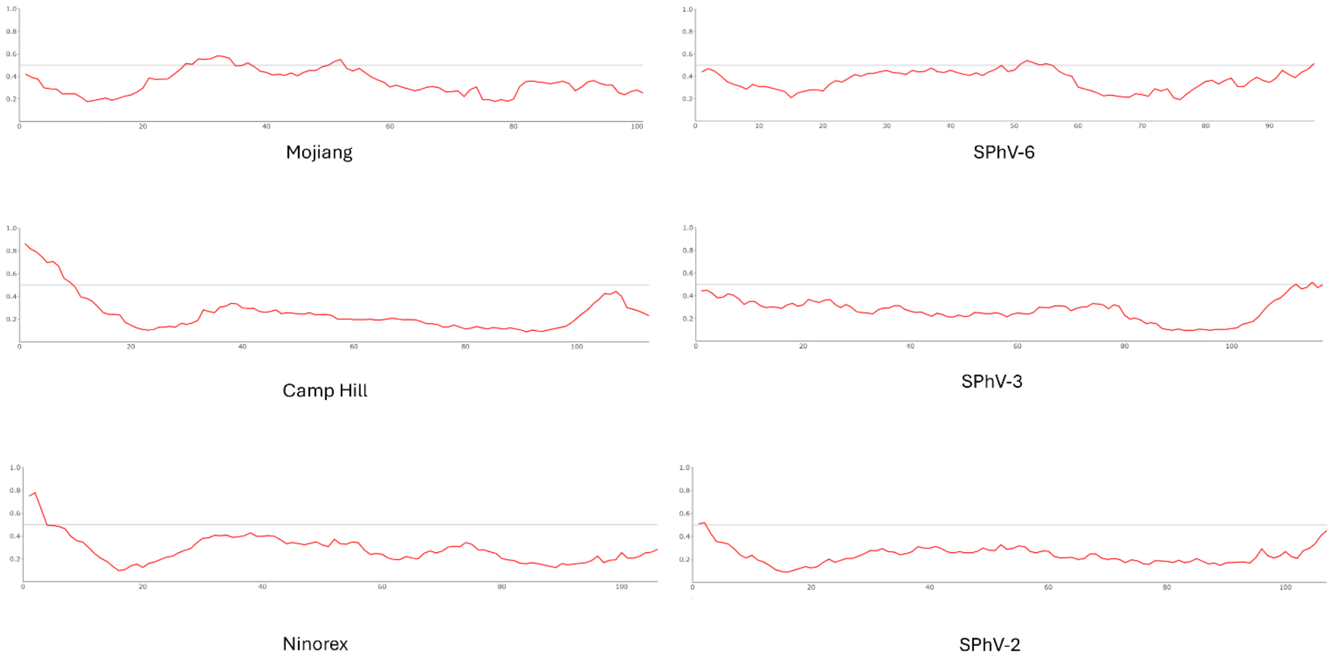



**Supplement 2 –** AIUPred output for a subset of XA protein sequences. 1.0 indicates a high disorder prediction.

| Virus | Group | Topology |
| --- | --- | --- |
| **LS-SCDW-1** | **GI** | OOOOOOOOOOOOOOOOOOOOOOOOOOOOOOOOOOOOOOOOOOOOOOOOOOOOOMMMMMMMMMMMMMMMMMMMMMIIIIIIIIIIIIIIIIIIIIIIIIIIIIIIIIIIIIIIIIIIIIIIIIIIIIIIIIIIIIIIIIIIIIIIIIIIIIIIII |
| **Resua** | **GI** | OOOOOOOOOOOOOOOOOOOOOOOOOOOOOOOOOOOOOOOMMMMMMMMMMMMMMMMMMMMMIIIIIIIIIIIIIIIIIIIIIIIIIIIIIIIIIIIIIIIIIIIIIIIIIIIIIIIIIIIIIIII |
| **J.C.shantun1** | **GI** | OOOOOOOOOOOOOOOOOOOOOOOOOOOOOOOOOOOOMMMMMMMMMMMMMMMMMMMMMMMMMIIIIIIIIIIIIIIIIIIIIIIIIIIIIIIIIIIIIIIIIIIIIIIIIIIIIIIIIII |
| **C.tanakae** | **GI** | OOOOOOOOOOOOOOOOOOOOOOOOOOOOOOOOOOOOOOOMMMMMMMMMMMMMMMMMMMMMIIIIIIIIIIIIIIIIIIIIIIIIIIIIIIIIIIIIIIIIIIIIIIIIIIIIIIIIIII |
| **C.attenuata1** | **GI** | OOOOOOOOOOOOOOOOOOOOOOOOOOOOOOOOOOOOOOOMMMMMMMMMMMMMMMMMMMMMIIIIIIIIIIIIIIIIIIIIIIIIIIIIIIIIIIIIIIIIIIIIIIIIIIIIIIIIIII |
| **SPhV-6** | **GI** | OOOOOOOOOOOOOOOOOOOOOOOOOOOOOOOOOOOMMMMMMMMMMMMMMMMMMMMMIIIIIIIIIIIIIIIIIIIIIIIIIIIIIIIIIIIIIIII |

**Supplement 3 –** X protein sequences wherein the predicted topology was outside-transmembrane-inside. O indicates an external residue, M indicates a transmembrane residue, I indicates an internal residue.

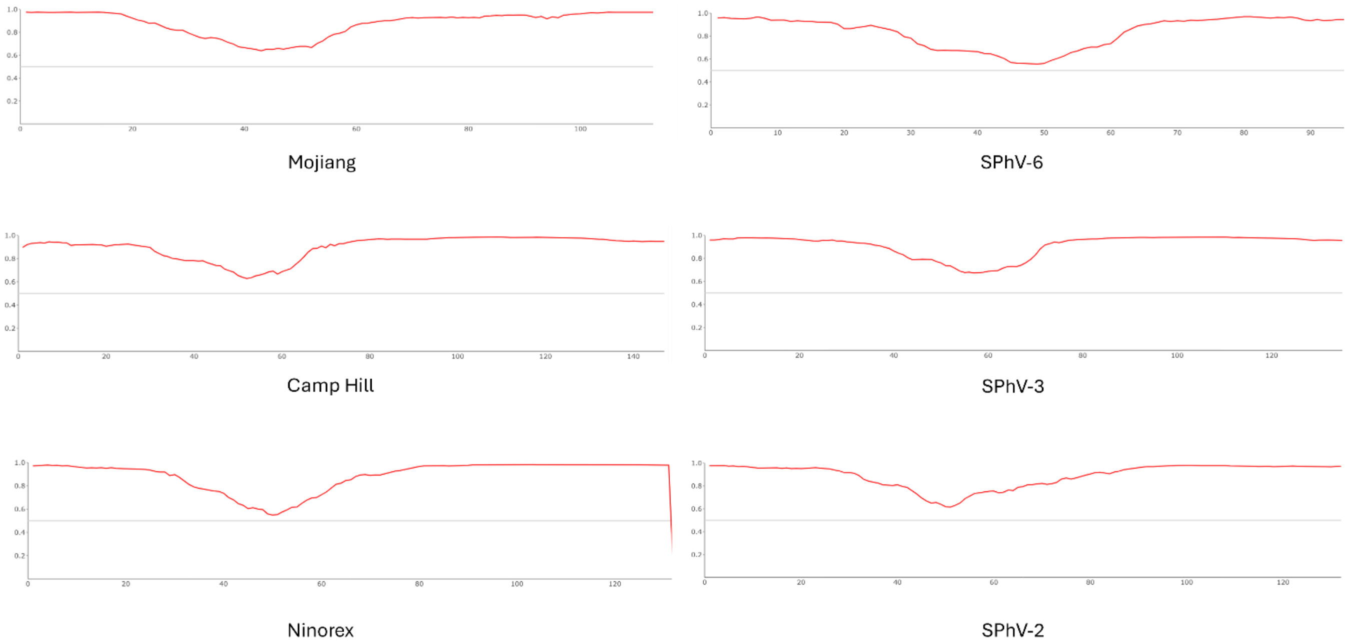



**Supplement 4 –** AIUPred output for a subset of X protein sequences. 1.0 indicates a high disorder prediction.

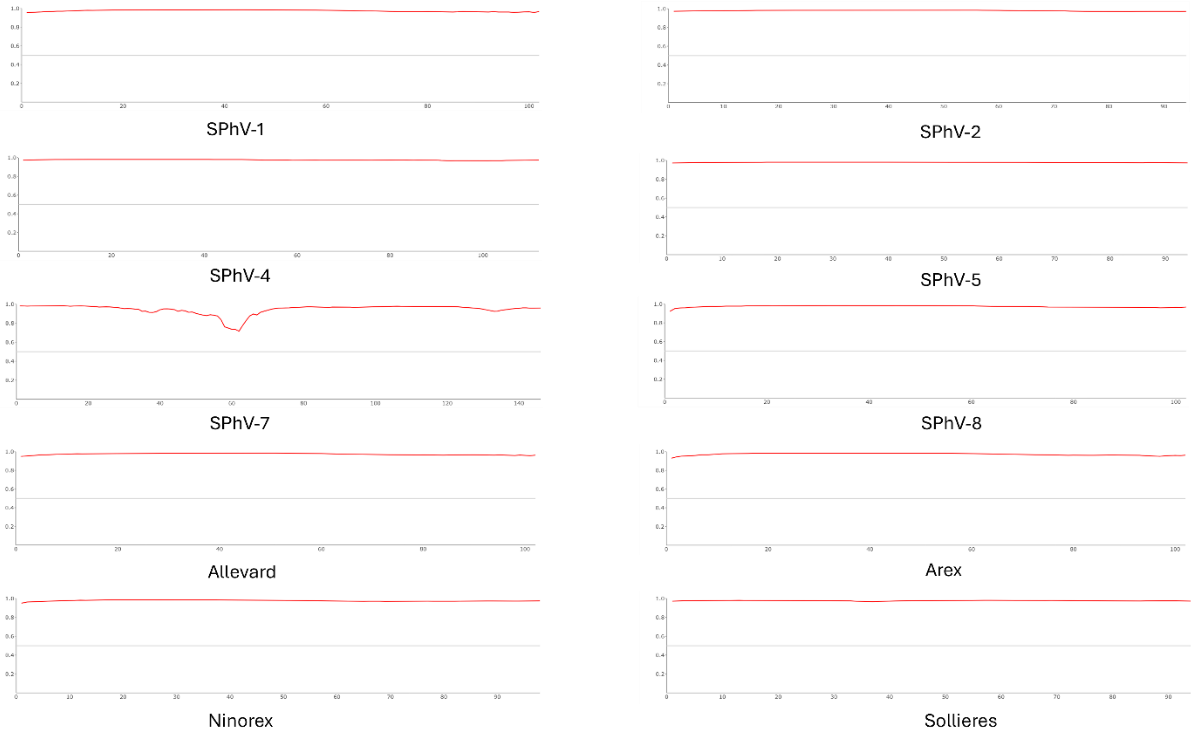


**Supplement 5 –** AIUPred output for a subset of X1 protein sequences. 1.0 indicates a high disorder prediction.
